# Unifying Kinship and Population Differentiation through Genetic Distances

**DOI:** 10.64898/2026.12.29.777443

**Authors:** Kazuharu Misawa

## Abstract

Accurate inference of genetic relatedness is essential in genetic studies and clinical applications. Although the KING kinship coefficient is widely used for relationship inference, its estimates can be negative for unrelated individuals from genetically differentiated populations. In this study, we investigated the relationship between KING kinship coefficients and population differentiation using a distance-based approach termed genetic geometry. We demonstrated that the KING kinship estimator can be expressed as

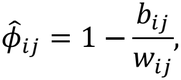

where *b*_*ij*_ and *w*_*ij*_ represent the mean between-individual and within-individual genetic distances, respectively. This formulation provides a direct mathematical connection between genetic relatedness and population differentiation, allowing the mean KING kinship coefficient for unrelated individuals from different populations to be approximated by −*F*_*ST*_/(1 − *F*_*ST*_), where *F*_*ST*_ is Hudson’s fixation index. We evaluated this relationship using genome-wide genotype data from 2,583 individuals representing 26 populations in the 1000 Genomes Project. Across 325 population pairs, the predicted and observed mean KING kinship coefficients were strongly correlated (Pearson’s *r* = 0.975, *P* < 10^−200^). However, the regression slope was 1.76 rather than the theoretically expected value of 1, indicating a quantitative discrepancy between the approximation and empirical observations. These findings establish genetic geometry as a distance-based framework for understanding the relationship between genetic relatedness and population differentiation, while highlighting the need to account for differences between individual-level and population-level averages.

## 1. Introduction

Accurate inference of genetic relationships is essential in genetic studies and clinical practice. In particular, parentage testing is an important approach for identifying sample mix-ups and verifying biological relationships among individuals. Reliable identification of genetic relationships is also a fundamental first step in linkage analysis and the investigation of Mendelian disorders. Therefore, accurate estimation of genetic relatedness is crucial for ensuring the reliability of genetic analyses.

One of the most widely used measures of genetic relatedness is the KING kinship coefficient (*ϕ*), introduced by Manichaikul et al. (1) and implemented in PLINK 2.0. (2) Conventional estimators of kinship coefficients often depend on allele frequencies in the population from which the samples originate. However, when individuals have different ancestral backgrounds, a single set of population allele frequencies may not adequately represent both individuals. In such cases, population structure can affect the estimated kinship coefficient, making its interpretation less straightforward. Interestingly, Manichaikul et al. (1) showed that the KING kinship estimator converges to a negative value when two unrelated individuals originate from different populations. This observation raises an important question: can the negative kinship estimate be quantitatively explained by the degree of genetic differentiation between populations?

Previous studies have explored the relationship between genetic relatedness and population differentiation. Weir and Goudet (3) developed a unified framework based on allelic matching, while Ochoa and Storey (4) investigated the estimation of kinship coefficients and *F*_*ST*_ under complex population structures.

In this study, we investigate the relationship between the KING kinship coefficient and the fixation index (*F*_*ST*_) (5), a widely used measure of population differentiation. To establish this relationship, we adopt a distance-based approach, termed genetic geometry, and demonstrate that the KING kinship coefficient can be expressed as

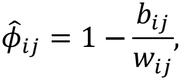

where *b*_*ij*_ and *w*_*ij*_ represent the mean between-individual and within-individual genetic distances, respectively. Using this formulation, we derive an approximate relationship between the expected KING kinship coefficient and *F*_*ST*_ for unrelated individuals from different populations, accounting for differences between individual-level and population-level averages. We further examine this relationship using genome-wide genotype data from the 1000 Genomes Project (6). Our findings provide a quantitative framework for interpreting kinship coefficients across genetically differentiated populations.

## 2. Materials and Methods

### 2.1. Mathematical framework

#### 2.1.1. Definition of genetic distances

We consider two diploid individuals, *i* and *j*, each carrying two homologous chromosomes, denoted by *i*_1_, *i*_2_ and *j*_1_, *j*_2_, respectively. We define the genetic distance *d*(*A, B*) between two homologous chromosomes *A* and *B* as the number of nucleotide differences at corresponding sites. Thus, the genetic distance between the two homologous chromosomes of an individual corresponds to the number of heterozygous sites in that individual.

For individuals *i* and *j*, we define the mean within-individual genetic distance, *w*_*ij*_, as

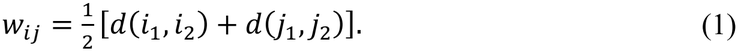

This quantity represents the mean number of heterozygous sites in the two individuals.

We also define the mean between-individual genetic distance, *b*_*ij*_, as the average distance over all four possible pairs of chromosomes, with one chromosome selected from each individual:

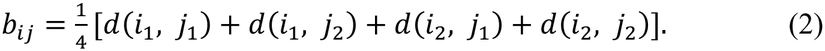

Finally, we define the ratio of between-individual to within-individual genetic distances as

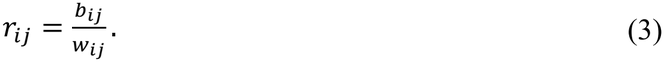

This ratio provides a dimensionless measure of genetic distance between two individuals relative to their within-individual genetic diversity.

#### 2.1.2. Relationship between genetic distances and the KING kinship coefficient

Manichaikul et al. (1) introduced the KING-robust estimator, which estimates kinship coefficients without requiring population allele frequencies to be calculated from the entire sample. For two individuals *i* and *j*, the estimator is given by Equation (9) of their study:

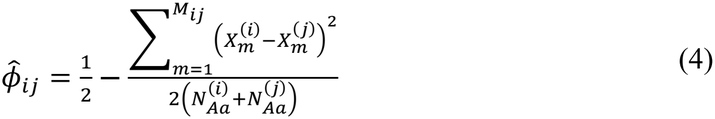

Here, 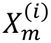 and 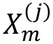 denote the genotype scores (0, 1, or 2) at SNP *m*, and 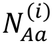 and 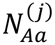 denote the numbers of heterozygous SNPs in the two individuals.

Only SNPs with non-missing genotypes in both individuals are included, and *M*_*ij*_ denotes the number of such SNPs.

Manichaikul et al. (1) further demonstrated that, for unrelated individuals from different populations, the estimator converges to a negative value given by

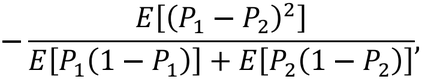

where *P*_1_ and *P*_2_ represent allele frequencies in the two populations (their Equation 10).

To express this estimator in terms of genetic distances, we represent the two alleles of individual *i* at SNP *m* by *A*_*m*_, *B*_*m*_ ∈ {0, 1}, and those of individual *j* by *C*_*m*_, *D*_*m*_ ∈ {0, 1}. The genotype scores can then be written as

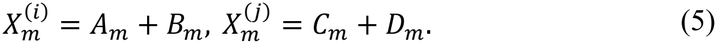

For two binary alleles *U, V* ∈ {0, 1}, the squared difference satisfies

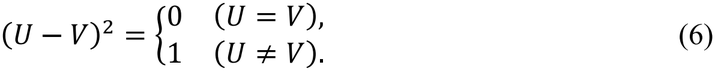

Thus, the squared difference equals 1 when the two alleles differ and 0 otherwise. Using Equation (5), the squared difference between genotype scores can be expanded as

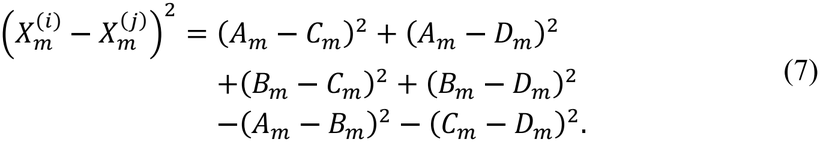

Summing over all SNPs, the first four terms on the right-hand side correspond to four times the mean between-individual genetic distance, *b*_*ij*_, whereas the last two terms correspond to twice the mean within-individual genetic distance, *w*_*ij*_. Therefore,

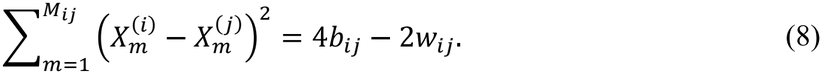

Furthermore, the total number of heterozygous SNPs in the two individuals is

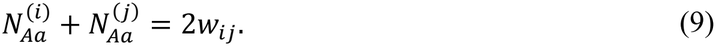

Substituting Equations (8) and (9) into Equation (4), we obtain

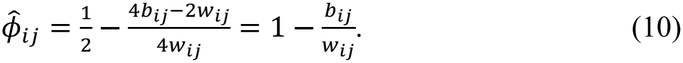

Since *r*_*ij*_ = *b*_*ij*_/*w*_*ij*_, the KING-robust estimator can be expressed as

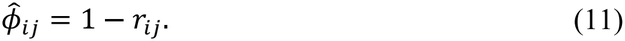

This identity provides a geometric interpretation of the KING kinship coefficient as one minus the ratio of between-individual to within-individual genetic distances.

It should be noted that this identity applies to the estimator defined in Equation (9) of Manichaikul et al. (2010). Their Equation (11), which uses the smaller of the two individual heterozygosity counts, represents a different estimator and does not generally satisfy the same identity.

#### 2.1.3. Relationship between the KING kinship coefficient and population differentiation

Hudson et al. (5) defined the fixation index (*F*_*ST*_) in terms of genetic differences within and between populations. Using the notation introduced above, Hudson’s *F*_*ST*_ can be expressed as

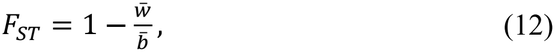

where 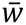 and 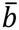 represent the mean within-population and between-population genetic distances, respectively. Here, the averages are taken over pairs of individuals sampled from the two populations, rather than over a single pair of individuals.

Rearranging Equation (12), we obtain

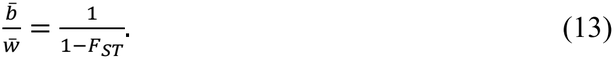

On the other hand, Equation (11) gives the KING kinship coefficient for each pair of individuals as

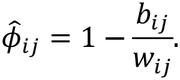

Therefore, the arithmetic mean of the KING kinship coefficients over *n* individual pairs is

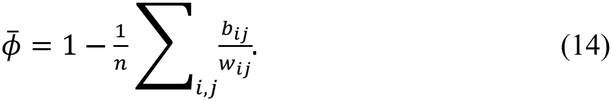

Importantly, the mean of the ratios is not generally equal to the ratio of the means:

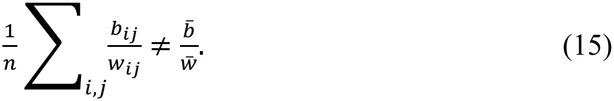

Consequently, the relationship between the mean KING kinship coefficient and *F*_*ST*_ cannot be obtained by directly substituting Equation (13) into Equation (14).

To examine this difference, we consider the ratio *r*_*ij*_ = *b*_*ij*_/*w*_*ij*_. The ratio of the mean genetic distances can be written as

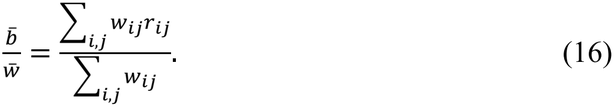

Thus, the ratio of the means corresponds to a weighted arithmetic mean of *r*_*ij*_, with weights proportional to *w*_*ij*_, whereas Equation (14) involves the unweighted arithmetic mean of *r*_*ij*_.

The relationship between these two quantities can be expressed as

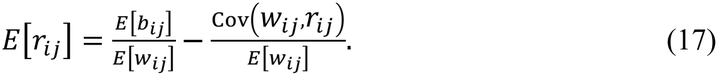

Combining Equations (13), (14), and (17), we obtain

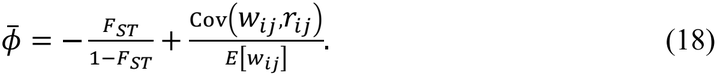

Therefore, when the covariance between *w*_*ij*_ and *r*_*ij*_ is negligible, the mean KING kinship coefficient can be approximated by

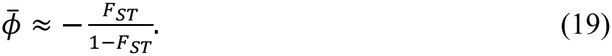

### 2.2. Analysis of the 1000 Genomes Project data

#### 2.2.1. Genotype data and sample selection

We used autosomal genotype data from the 1000 Genomes Project. The dataset initially comprised 3,202 individuals. After excluding individuals with known familial relationships, 2,583 individuals were retained for subsequent analyses. These individuals were classified into 26 populations according to the population labels provided by the 1000 Genomes Project. Thus, the subsequent analyses were restricted to individuals with no known familial relationships.

#### 2.2.2. Estimation of population differentiation

Population differentiation was quantified using Hudson’s *F*_*ST*_, calculated with PLINK 2.0 using the --fst POP method=hudson option. Pairwise *F*_*ST*_ values were calculated for the 26 populations, yielding 325 distinct population pairs.

#### 2.2.3. Estimation of KING kinship coefficients

Pairwise KING kinship coefficients 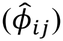 were calculated using the --make-king-table option in PLINK 2.0. The resulting estimates were grouped according to the population assignments of individuals *i* and *j*. For each population pair, the arithmetic mean of the KING kinship coefficients was calculated.

#### 2.2.4. Comparison between population differentiation and kinship coefficients

For each population pair, the mean KING kinship coefficient was compared with the theoretical prediction based on Hudson’s *F*_*ST*_:

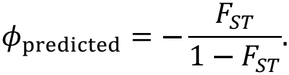

The relationship between the observed mean kinship coefficient and the predicted value was evaluated using linear regression.

## 3. Results

### 3.1. Geometric interpretation of the KING kinship coefficient

We demonstrated that the KING kinship coefficient can be expressed in terms of genetic distances between homologous chromosomes as

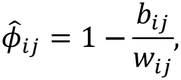

where *b*_*ij*_ and *w*_*ij*_ represent the mean between-individual and within-individual genetic distances, respectively. This identity provides a geometric interpretation of the KING kinship coefficient as one minus the ratio of these two distances.

For two unrelated individuals sampled from the same population, the expected between-individual genetic distance is equal to the expected within-individual genetic distance. Consequently, the ratio of the expected between-individual to within-individual genetic distances is 1, corresponding to a KING kinship coefficient near 0.

In contrast, genetically related individuals share chromosomes inherited from common ancestors, resulting in a smaller between-individual genetic distance. For example, a parent and offspring share one allele identical by descent at each autosomal locus. Under the assumption of a homogeneous population, the expected between-individual genetic distance is three-quarters of the expected within-individual genetic distance, corresponding to a kinship coefficient of 1/4.

These results demonstrate that genetic relatedness can be interpreted in terms of the relative magnitude of between-individual and within-individual genetic distances.

The expected genetic distance ratios for different degrees of relatedness are summarized in Table 1. The ratio is 1 for unrelated individuals, 3/4 for parent–offspring pairs and full siblings, and 1/2 for monozygotic twins. For second- and third-degree relatives, the corresponding ratios are 7/8 and 15/16, respectively. Thus, closer genetic relationships are associated with smaller ratios of between-individual to within-individual genetic distances.

**Table 1.**
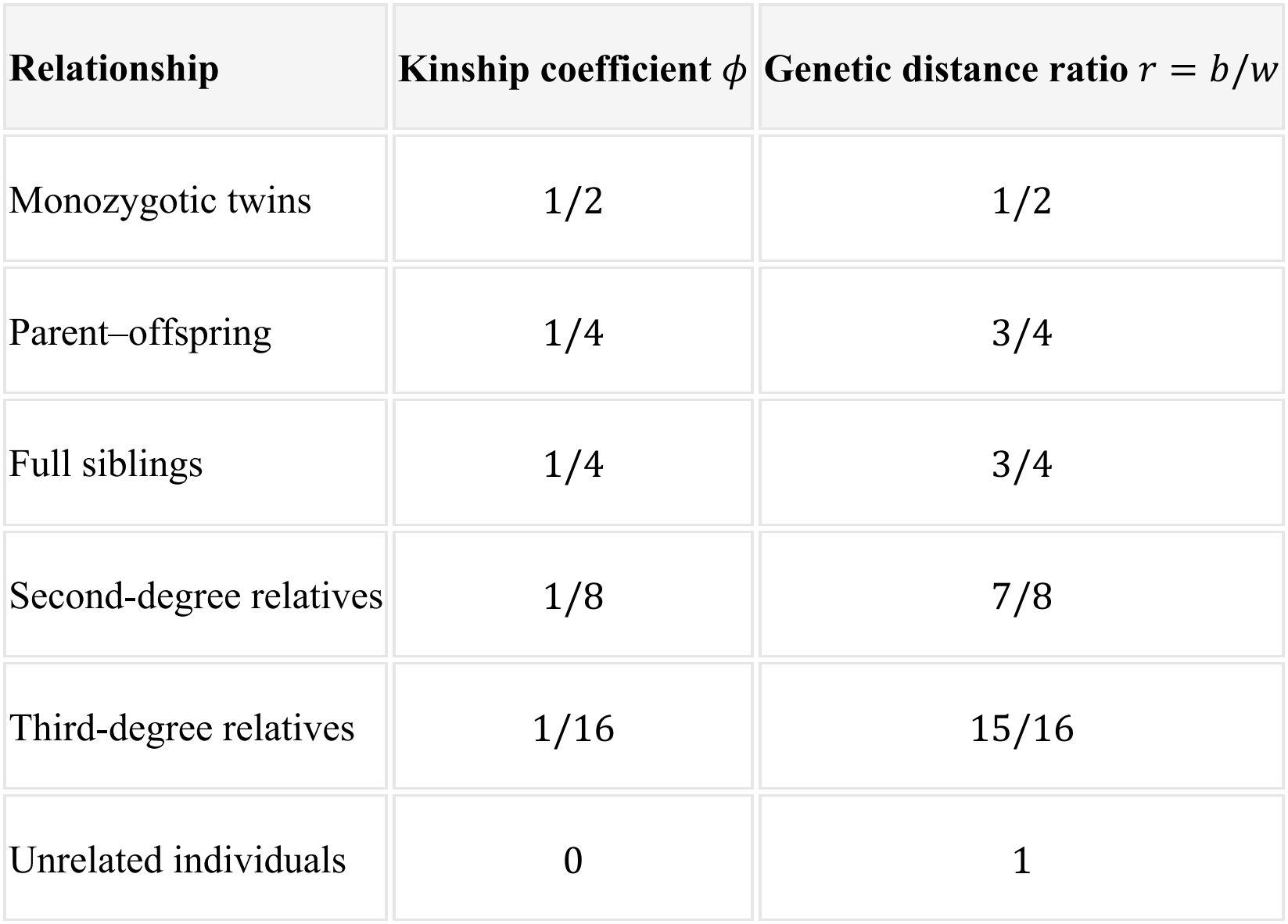
Expected kinship coefficients and genetic distance ratios for different relationships. **Table legend** *Table 1. Expected kinship coefficients and genetic distance ratios for different degrees of genetic relatedness. The genetic distance ratio is defined as r*_*ij*_ = *b*_*ij*_/*w*_*ij*_, *where b*_*ij*_ *and w*_*ij*_ *represent the mean between-individual and within-individual genetic distances, respectively. The values of r are obtained from the relationship ϕ* = 1 − *r. These values represent theoretical ratios under the assumption that both individuals originate from the same homogeneous population*.

### 3.2. Relationship between the KING kinship coefficient and population differentiation

Our mathematical framework revealed a relationship between the mean KING kinship coefficient and population differentiation, as measured by Hudson’s *F*_*ST*_. For unrelated individuals sampled from two genetically differentiated populations, the mean KING kinship coefficient can be approximated by

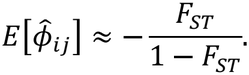

This relationship predicts that the mean KING kinship coefficient becomes increasingly negative as population differentiation increases, even in the absence of close genetic relatedness.

However, this approximation depends on the covariance between within-individual genetic distance and the ratio of between-individual to within-individual genetic distances, as derived in Section 2.1.3. When this covariance is negligible, the mean KING kinship coefficient is approximately determined by *F*_*ST*_ alone. Otherwise, deviations from the predicted relationship are expected.

### 3.3. Empirical relationship between population differentiation and KING kinship coefficients

We compared the observed mean KING kinship coefficients with the values predicted by the theoretical relationship

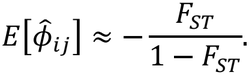

A statistically significant association was observed between the predicted and observed kinship coefficients (Figure 1). The regression slope was *β* = 1.76, indicating that the observed relationship was steeper than the theoretical prediction of a unit slope. These results demonstrate that population differentiation is associated with negative KING kinship coefficients, consistent with the qualitative prediction of our theoretical framework. However, the deviation of the regression coefficient from unity indicates that the theoretical approximation does not fully account for the observed relationship.

**Figure 1.**
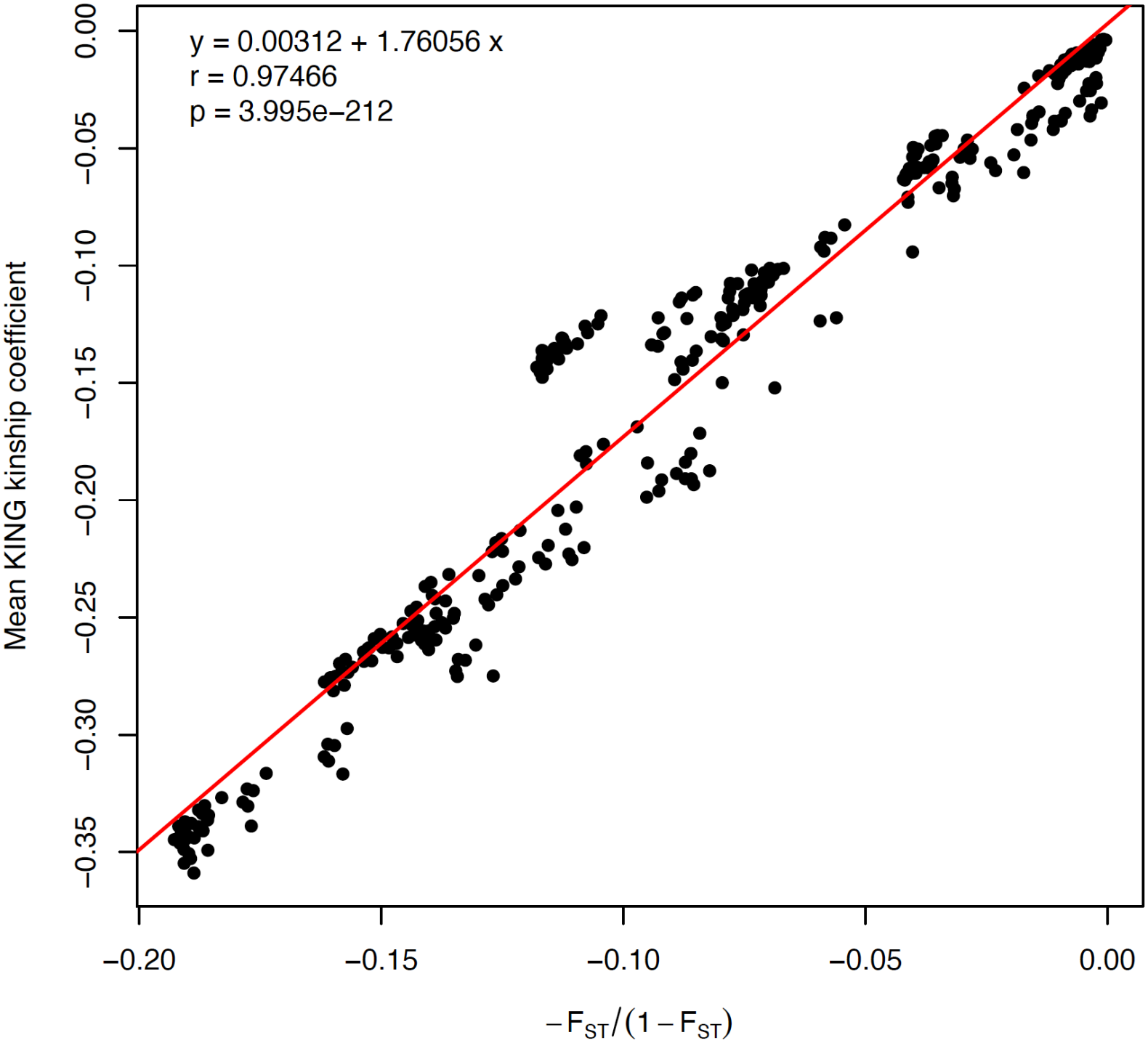
Relationship between population differentiation and mean KING kinship coefficients. Each point represents one of 325 population pairs from the 1000 Genomes Project. The horizontal axis shows the theoretical prediction, −*F*_*ST*_/(1 − *F*_*ST*_), calculated using Hudson’s *F*_*ST*_, and the vertical axis shows the observed mean KING kinship coefficient for each population pair. The red line represents the linear regression fit (*y* = 0.00312 + 1.76056*x*). A strong correlation was observed between the predicted and observed values (Pearson’s *r* = 0.97466, *P* = 3.995 × 10^−212^).

## Discussion

The present study provides a geometric interpretation of the KING kinship coefficient (1) and establishes a mathematical connection between genetic relatedness and population differentiation. We demonstrated that the KING kinship coefficient can be expressed as one minus the ratio of between-individual to within-individual genetic distances. This identity provides an intuitive interpretation of genetic relatedness in terms of DNA sequence differences. Furthermore, we derived a relationship between the expected KING kinship coefficient of unrelated individuals from different populations and Hudson’s *F*_*ST*_ (5). Analysis of the 1000 Genomes Project data (6) revealed a strong correlation between the observed mean KING kinship coefficients and the values predicted from *F*_*ST*_, supporting the qualitative relationship between genetic relatedness and population differentiation.

### 4.1. Genetic geometry as a distance-based framework

The primary contribution of the present study is not the introduction of a new kinship estimator, but the formulation of genetic relatedness and population differentiation directly in terms of DNA sequence distances, without relying on population allele frequencies as fundamental quantities. Although this distance-based formulation is mathematically related to conventional population-genetic approaches, it provides an alternative perspective in which genetic distances serve as the common basis for describing variation within individuals, between individuals, and between populations. Genetic geometry provides an alternative, distance-based framework for describing genetic variation. By treating distances between DNA sequences as fundamental quantities rather than starting from population allele frequencies, this approach allows genetic relatedness and population differentiation to be expressed within a common mathematical framework. Although distance-based and allele-frequency-based formulations are mathematically related, they offer different perspectives on genetic variation. The distance-based formulation is particularly useful because it directly connects genetic differences between chromosomes within individuals to those between individuals and populations, without requiring explicit estimation of population allele frequencies.

### 4.2. Discrepancy between theoretical predictions and empirical observations

Despite the strong correlation between the theoretical predictions and the observed mean KING kinship coefficients, the regression slope was 1.76 rather than the theoretically expected value of 1. This discrepancy suggests that the theoretical approximation does not fully explain the quantitative relationship observed in the 1000 Genomes Project data. One possible explanation is the difference between the mean of individual distance ratios and the ratio of population-level mean distances. As demonstrated in our mathematical framework, this difference depends on the covariance between within-individual genetic diversity and the ratio of between-individual to within-individual genetic distances. Differences in population-specific heterozygosity, sampling variation, and the weighting of genetic distances across populations may also contribute to the observed discrepancy. Further investigation is required to determine the relative contributions of these factors.

### 4.3. Implications for genetic relationship inference across populations

The relationship between KING kinship coefficients and population differentiation has potential implications for genetic relationship inference across populations. In particular, negative KING kinship coefficients between unrelated individuals from genetically differentiated populations should not necessarily be interpreted as estimation errors, but may reflect underlying population structure. The distance-based framework presented here provides a theoretical basis for interpreting such values in relation to *F*_*ST*_. Further refinement of this framework may improve the interpretation of kinship estimates when individuals have different ancestral backgrounds, including applications to parentage testing and the identification of sample mix-ups.

## 5. Conclusions

In this study, we demonstrated that the KING kinship coefficient can be expressed as a ratio of genetic distances between and within individuals, providing a geometric interpretation of genetic relatedness. This distance-based formulation establishes a mathematical connection between kinship coefficients and population differentiation, as measured by Hudson’s *F*_*ST*_. Analysis of the 1000 Genomes Project data revealed a strong correlation between the observed mean KING kinship coefficients and the values predicted from *F*_*ST*_, although the regression slope deviated from the theoretical prediction. These findings demonstrate the potential of genetic geometry as a unified framework for understanding genetic relatedness and population differentiation. The distinctive feature of genetic geometry is that it describes genetic variation directly through DNA sequence distances, without requiring population allele frequencies as fundamental quantities. Although mathematically related to conventional population-genetic approaches, this framework offers a different perspective on the relationship between genetic relatedness and population differentiation. Further investigation of the quantitative discrepancy between theoretical predictions and empirical observations will be necessary to refine this framework.

## Author Contributions

Conceptualization, K.M.; methodology, K.M.; software, K.M.; validation, K.M.; formal analysis, K.M.; investigation, K.M.; resources, K.M.; data curation, K.M.; writ-ing—original draft preparation, K.M.; writing—review and editing, K.M.; visualization, K.M.; supervision, K.M.; project administration, K.M.; funding acquisition, K.M. The author has read and agreed to the published version of the manuscript.

## Data Availability Statement

The genotype data analyzed in this study were obtained from publicly available VCF files provided by the 1000 Genomes Project. All data used in this study are publicly accessible through the 1000 Genomes Project data repository (https://www.internationalgenome.org).

## Acknowledgments

During the preparation of this manuscript, the author used Microsoft Copilot (2026) for idea organization and to improve the clarity and fluency of the English text.

